# Residential-level BTEX exposure induces aging-associated programs in brain and peripheral immune cells

**DOI:** 10.64898/2026.12.19.774352

**Authors:** Sydney Scofield, Lisa Koshko, Divine Sutherland, Hashan Jayarathne, Dulmalika Herath Manchanayake, Noah W Doyle, Lukas Stilgenbauer, Katherine Gudziel, Judy Westrick, Bailey AM Gordon, Steven J Korzeniewski, Shoshana Yakar, Marianna Sadagurski

## Abstract

Benzene, toluene, ethylbenzene, and xylenes (BTEX) are among the most common volatile pollutants in urban and indoor air. A recent analysis of 757 locations in 46 countries linked short-term increases in ambient BTEX to higher all-cause, cardiovascular, and respiratory mortality, and identified no safe threshold. However, the biological mechanisms linking BTEX to mortality, and the cells that respond to it, remain unknown. We exposed genetically heterogeneous UM-HET3 male mice to 0.1 ppm BTEX from 6 to 12 months of age using a mixture ratio based on measurements in selected Detroit homes. To our knowledge, this is the first controlled study of BTEX exposure at residential levels. Exposure increased circulating TNF-α, KC/GRO, and IL-10, induced anxiety-like behavior, and reduced vertebral trabecular bone, without changing body weight. RNA sequencing showed tissue-specific signatures of microglia and bone marrow after 3 months of exposure, with a heat-shock response in microglia and degradative proteostasis in bone marrow. After 6 months of exposure, we profiled blood PBMCs, microglia, and bone marrow and found enrichment for senescence, DNA damage, and chromatin programs, while ‘chaperone-mediated protein folding’ was the main pathway all three compartments had in common. Comparison with blood transcriptomes of free-ranging macaques after Hurricane Maria showed overlapping stress-responsive genes but opposite changes in heat-shock genes. Importantly, the transcriptional profile of bone marrow from BTEX-exposed mice predicted higher mortality across mammals, and a brain-specific clock assigned exposed microglia an older age, even though the mice were still adults at 12 months. These findings show that residential-level BTEX acts on immune cells in the brain and periphery, moving them toward profiles that predict aging and mortality, a possible biological route underlying associations with earlier mortality in people.

## Introduction

Benzene, toluene, ethylbenzene, and xylenes (BTEX) are among the most widespread and least regulated volatile organic compounds (VOCs) in the urban air^1^. Vehicle exhaust, fuel evaporation, oil refining, and gas operations release them outdoors, and they accumulate indoors from building materials and consumer products^2^, unburned and burned natural gas^3,4^, attached garages^5^, and vapor intrusion at contaminated sites^6,7^. Additionally, millions of people in the US live next to a major road^8^, which increases their exposure to VOCs. Benzene and related compounds have been tied to liver injury^9^, dementia and other brain disorders^10^, pregnancy and reproductive complications^11^, accelerated biological age^12,13^ and death^14,15^. A recent analysis of 757 locations in 46 countries associated short-term increases in ambient BTEX in urban populations with higher all-cause, cardiovascular and respiratory mortality^15^. Critically, total mortality rose by 0.57%, cardiovascular mortality by 0.42% and respiratory mortality by 0.68%. In a study on 261,909 UK city residents, higher outdoor benzene was associated with an 18% greater risk of developing dementia^10^. Occupational benzene exposure is also linked to epigenetic age acceleration in blood^12^, and BTEX exposures track with measures of biological aging in industrial workers^13^. Taken together, these epidemiological findings suggest that ambient-range BTEX exposure influences systemic aging processes rather than damaging a single organ.

Existing evidence fails in two complementary ways. Controlled exposures establish that benzene is genotoxic and myelotoxic and drives hematopoietic senescence through mitochondrial ROS-dependent branched-chain amino acid catabolism^16^, but at 10–50 ppm, three to four orders of magnitude above residential air. Epidemiology captures realistic exposures yet cannot separate BTEX from the rest of the exposome, nor move from association to mechanism. Mechanism is thus known only at uninhabitable concentrations, and realistic exposures only without mechanism, leaving the effect of chronic low-level BTEX on the slow processes of aging unresolved^17,18^.

VOCs can enter the central nervous system (CNS) either directly or via systemic inflammation initiated by the recruitment of immune cells in lung tissue^19^. Microglia, the CNS’s primary immune cells, are highly sensitive to environmental stressors, including oxidative, endoplasmic reticulum (ER), and proteostatic stress, which can trigger cellular senescence and inflammation^20–22^. These processes contribute to the persistent pro-inflammatory environment characteristic of aging and neurodegeneration. Microglia also regulate astrocyte immune functions by releasing IL-1α, TNFα, and C1q, which push astrocytes toward a pro-inflammatory, neuron-damaging phenotype^23–26^, and VOC exposure has been shown to activate microglia in humans and rodents^43,27,28,23,29^. Aging adds another layer, as increased blood–brain barrier (BBB) permeability allows peripheral monocytes and T cells to infiltrate the CNS^30^, linking the central and peripheral immune compartments. Outside the brain, VOCs impair hematopoiesis, skew myeloid differentiation and prime inflammatory responses^16^, and bone marrow progenitors, being among the most proliferative cells in the body, are the most vulnerable to benzene^18^. Yet, it is unclear whether BTEX damages tissues independently or triggers a coordinated, tissue-wide aging response.

Here we exposed genetically heterogeneous UM-HET3 mice^31^ to household-level, low concentrations (0.1 ppm) of BTEX for 6 months, from 6 to 12 months of age. Selection of BTEX concentrations and ratio was based on measurements from major urban cities^6^. We profiled microglia, bone marrow CD11b⁺ cells, and blood CD11b⁺ cells by RNA sequencing, and we compared the results with two outside references: a mortality-predicting transcriptomic atlas built from more than 11,000 mouse, rat, macaque, and human transcriptomes^32^, and blood transcriptomes from free-ranging rhesus macaques before and after Hurricane Maria^33^. We show that over time, immune cells across all three compartments converged on senescence and chaperone-mediated proteostasis, and the signature shifted toward the transcriptional state that predicts mortality across mammals.

## Methods

### Evidence informing experimental BTEX concentrations and composition Modeled outdoor concentrations

We obtained 2021 census-block estimates of annual-average, all-source ambient concentrations of benzene, toluene, ethylbenzenes (mixed isomers), and xylene concentrations from the US Environmental Protection Agency’s Multipollutant Platform. For each compound, we used the total concentration field in the https//gaftp.epa.gov/air/multipollutant_platform/2021. We linked 15-digit census-block identifiers to 2020 Census population counts and aggregated the block estimates by 11-digit tract identifier. For compound j in tract t, the population-weighted concentration was

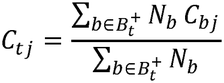

Where 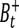 is the set of populated blocks in tract *t*, *N_b_* is the population of block b, and C_bj_ is its modeled concentration. A tract estimate was displayed only if the tract had a non-zero population and concentration estimates for all populated blocks. Coverage was evaluated separately for each compound, and tracts that failed these criteria were classified as having no usable estimate. Display areas comprised selected county groupings: Suffolk, Middlesex, Norfolk and Essex counties (Boston); Wayne, Oakland and Macomb counties (Detroit); Los Angeles and Orange counties (Los Angeles); the Bronx, Kings, New York, Queens and Richmond counties (New York City); and Allegheny, Armstrong, Beaver, Butler, Fayette, Washington, and Westmoreland counties (Pittsburgh). Estimates were joined to 2020 Census cartographic tract boundaries at 1:500,000 scale and drawn in an Albers equal-area projection. City reference points show orientation and are not monitoring sites. Concentration categories were <0.25, 0.25 to <0.50, 0.50 to <1.00, and ≥1.00 µg m^-3^; these are visualization thresholds, not health-based limits.

### Household measurements and chamber concentrations

We extracted published summary statistics from Table 1 of Chin et al.^6^ for 126 Detroit households of children with asthma sampled in 2009–2010, in which indoor VOCs were measured using integrated seven-day passive sampling and thermal-desorption gas chromatography–mass spectrometry. We used the reported distributions of household-average concentrations across sampling visits and not individual-visit maxima. No individual household values were reconstructed.

Measured chamber concentrations of 0.012, 0.049, 0.006 and 0.029 ppm for benzene, toluene, ethylbenzene and *m*-xylene were converted to mass concentrations as

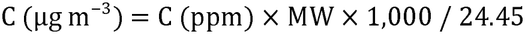

assuming 25 °C and 1 atm, with molecular weights of 78.11, 92.14 and 106.17 g mol⁻¹ for benzene, toluene and ethylbenzene/xylenes. This gives approximately 38.3, 184.7, 26.1 and 126.0 µg m⁻³. Chin et al. reported *m*- and *p*-xylene jointly and *o*-xylene separately. We therefore plotted the chamber *m*-xylene concentration on a separate row.

### Mixture composition

Residential composition was calculated from the published arithmetic means of 2.27 µg m⁻³ benzene, 11.62 µg m⁻³ toluene, 1.72 µg m⁻³ ethylbenzene and 8.36 µg m⁻³ total xylenes (the sum of the *m,p*- and *o*-xylene means). Each mean was divided by its molecular weight and normalized across the four groups as

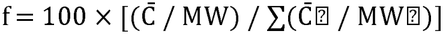

which gave residential proportions of 11.6%, 50.4%, 6.5% and 31.5%. These percentages describe the mixture obtained from the compound-specific household means. The four reported chamber settings totaled 0.096 ppm. Dividing each setting by this total gave molar shares of 12.50% benzene, 51.04% toluene, 6.25% ethylbenzene and 30.21% *m*-xylene. Modeled outdoor estimates, measured indoor concentrations, and chamber concentrations describe different settings and averaging periods, and we compared them descriptively without assuming they are equivalent. Data processing and visualization for Figure 1 used SAS 9.4M7.

**Figure 1:**
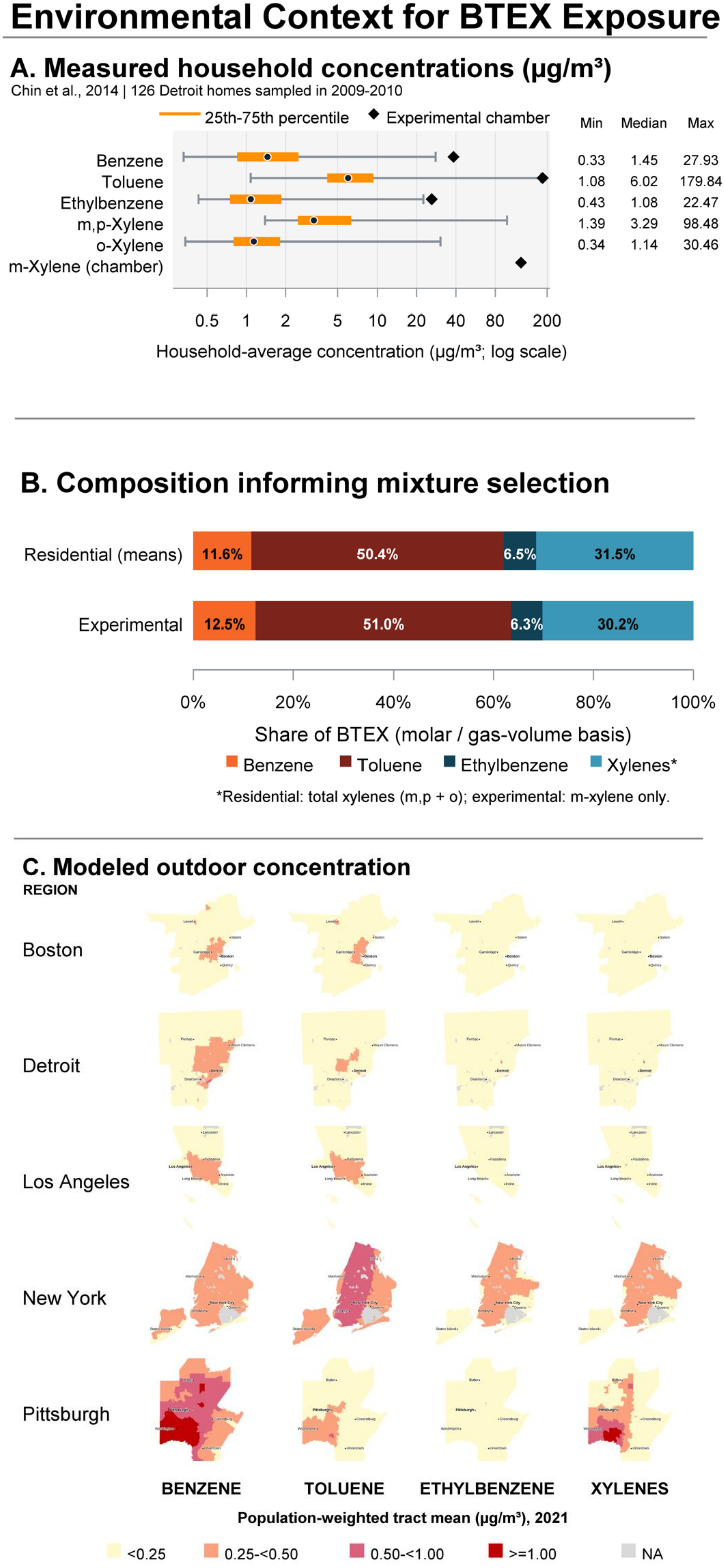
Experimental BTEX mixture in the context of measured indoor and modeled outdoor concentrations. **a**, Distributions of household-average concentrations of benzene, toluene, ethylbenzene and xylenes (BTEX) in 126 Detroit homes of children with asthma sampled in 2009–2010 by Chin et al.^6^ Orange segments show the interquartile range, circles the median and grey lines the minimum and maximum household averages. Diamonds indicate experimental chamber settings converted to µg m⁻³. Chamber *m*-xylene is shown on a separate row because the household study measured *m*- and *p*-xylene jointly and *o*-xylene separately. The concentration axis is logarithmic. **b**, Molar composition of the residential and experimental BTEX mixtures. Residential shares were calculated from the published mean concentrations after conversion to molar units. Experimental shares were calculated from each component’s chamber setting in ppm divided by the total of 0.096 ppm. The residential xylene share includes all three isomers. The experimental xylene share comprises *m*-xylene alone. **c**, Modeled annual-average outdoor concentrations in selected counties around Boston, Detroit, Los Angeles, New York City and Pittsburgh. Shading shows population-weighted census-tract means derived from 2021 US Environmental Protection Agency Multipollutant Platform estimates. All maps use the same concentration categories (µg m⁻³). Grey indicates no usable estimate (NA). Geographic scales vary by region.

### Animals and experimental BTEX exposure

Genetically heterogeneous UM-HET3 mice, produced by the standard four-way cross of (BALB/cByJ × C57BL/6J) F1 females with (C3H/HeJ × DBA/2J) F1 males^31^, were purchased from The Jackson Laboratory (Jax #036603). Male mice were exposed starting at 6 months of age, which is comparable to adulthood (30–40 years) in humans^34^, to filtered air (control) or to BTEX in custom inhalation chambers, as before^35,36^. Exposure began in adulthood to model chronic, low-level exposure that accumulates over the adult lifespan. Samples were collected at 9 and 12 months of age, when UM-HET3 mice are still young to middle-aged adults and not yet aged. Mice were exposed for 7-8 hours/day, 5 days/week for 6 weeks, followed by a 2-week break, and this cycle was repeated until sample collection at 9 and 12 months of age. BTEX was generated with the FlexStream™ automated permeation tube system (KIN-TEK Analytical) connected to the inhalation chambers^35,36^. Emissions from permeation tubes were diluted in ultra zero grade air, which allows precise control of gas concentrations and real-time monitoring and adjustment. The target mixture ratio was benzene:toluene:ethylbenzene:*m*-xylene of 1:5:1:3 by volume, based on residential measurements in Detroit homes^6^. Measured chamber concentrations were 0.012, 0.049, 0.006 and 0.029 ppm (approximately 0.1 ppm total; 12.5%, 51.0%, 6.3% and 30.2% of the mixture). This ratio is consistent with traffic-dominated urban compositions that influence indoor air (typical toluene/benzene ratio of 2–6)^1,6^.

Mice were provided access to food (standard chow diet, Purina Lab Diet #5001) and water *ad libitum* and housed in temperature-controlled rooms (22°C) on a 12-hour /12-hour dark-light cycle. All animal experiments were performed in accordance with NIH guidelines for Animal Care and Use, approved and overseen by the Wayne State University Institutional Animal Care and Use Committee (IACUC-23-11-6355). Only male mice were studied because female mice were resistant to the metabolic and inflammatory effects of benzene in our previous work^35,36^; sex was therefore not analyzed as a biological variable.

At 6 months of age, mice were randomly assigned to filtered air or BTEX exposure. Mice were housed 4-5 per cage; individual mice were treated as the experimental unit. The number of animals analyzed for each assay is given in the figure legends, and n always refers to individual mice (biological replicates) unless stated otherwise. Investigators who performed the studies were blinded to exposure group, and samples were identified by coded numbers. Bioinformatic analyses were performed with group labels known.

### Mouse tissue VOC analysis methods

Chamber BTEX ratios and exposure were validated by gas chromatography–mass spectrometry (GC-MS) analysis (Trace 1610 gas chromatograph coupled to a TSQ9610 triple quadrupole mass spectrometer) of food and water, along with brain tissue from exposed animals. For GC-MS analysis, rodent chow and UltraPure Distilled Water (Invitrogen #10977-015) were placed in the exposure chambers and exposed to 0.1ppm BTEX for 8 hours to match the normal daily regimen. For tissue VOC validation, brains were collected for GC-MS analysis. Where VOC levels were not detectable, half the detection limit was used in place for plotting and statistical analysis.

### Analytical Chemical Standards

DW-VOC Standard #1a (Benzene and Trichloroethylene; Cat No. 30219), DW-VOC Standard #2 (Toluene, Tetrachloroethylene, Ethylbenzene, and *m,o,p*-Xylenes; Cat No. 30038), Toluene-d8 Standard (Cat. No 30224), and Ethylbenzene-d10 Standard (Cat. No. 30029) were purchased from Restek (Centre County, PA, USA). *p*-Xylene-d10 (Item No. DLM-313-PK) and *o*-Xylene-d10 (Item No. DLM-808-5) were purchased from Cambridge Isotope Laboratories, Inc. (Tewksbury, MA, USA).

### Sample Analysis Preparation

Upon receipt, frozen mouse tissue was transferred from 2 mL centrifuge tubes into 20 mL GC headspace vials containing 10 mL of deionized water. Food samples (approximately 1 g) were likewise transferred to vials containing 10 mL of deionized water, while water samples (approximately 10 mL) were added directly to vials. All vials were sealed with stainless steel caps fitted with PTFE-lined silicone septa, and each sample was spiked with an internal standard mixture (toluene-d8, ethylbenzene-d10, *p*-xylene-d10, and *o*-xylene-d10) prior to analysis.

### Calibration and Quality Control

Calibrants were prepared by serial dilution of the reference standards. All calibrants and controls were prepared in 10 mL of deionized water in 20 mL GC headspace vials. Quantitation was assessed with a calibration curve ranging from 1 pg/mL to 1 ng/mL. Toluene-d8 was used as an internal standard for benzene, trichloroethylene, toluene, and tetrachloroethylene. Ethylbenzene-d10, *p*-xylene-d10, and *o*-xylene-d10 were used as internal standards for ethylbenzene, *m,p*-xylene, and *o*-xylene, respectively. The limit of detection for all compounds was 5 pg/mL, except for *m*- and *p*-xylene, which were assessed together at a limit of detection of 10 pg/mL.

### Instrument Parameters

Before injection, samples were incubated and agitated on the TriPlusTM RSH SMART robotic sampling system for 10 minutes at 40 °C and 500 rpm. Then samples were extracted with a SMART SPME Arrow (120 μm Carbon WR/PDMS coating) in the Heatex Stirrer for 1 minute at 40 °C and 1,000 rpm. SPME Arrow was then desorbed in the GC inlet for 1 minute.

Detection and identification of the VOCs were performed on a Trace 1610 gas chromatograph coupled to a TSQ9610 triple quadrupole mass spectrometer (Thermo Fisher Scientific, USA). The GC was fitted with a Restek Rtx-VMS capillary column (30 m × 0.25 mm × 1.4 μm) and a standard split/spitless injection port. All samples were injected in splitless mode using pure helium as the carrier gas at 1.2 mL/min and an injection port temperature of 260 °C. The GC oven program was as follows: hold at 35 °C for 2 minutes, ramp at 2 °C/min to 40 °C, ramp at 30 °C/min to 70 °C, ramp at 16 °C/min to 140 °C, ramp at 80 °C/min to 230 °C, and then hold for 2 minutes. The ionization energy was set at 50 V.

For MS/MS analysis, the ion source and transfer line temperatures were held at 300 °C and 240 °C, respectively. The target compounds were monitored in the MRM (Multiple Reaction Monitoring) mode. The retention times, the MRM transitions for quantitation and qualification, and the collision energies are detailed below:

### GC oven program

| Time (min) | Rate (°C/min) | Target Temperature (°C) |
|---|---|---|
| 0 - 2 | 0 | 35 |
| 2 - 4.5 | 2 | 40 |
| 4.5 – 5.5 | 30 | 70 |
| 5.5 – 9.875 | 16 | 140 |
| 9.875 – 13 | 80 | 230 |

### MS/MS MRM mode

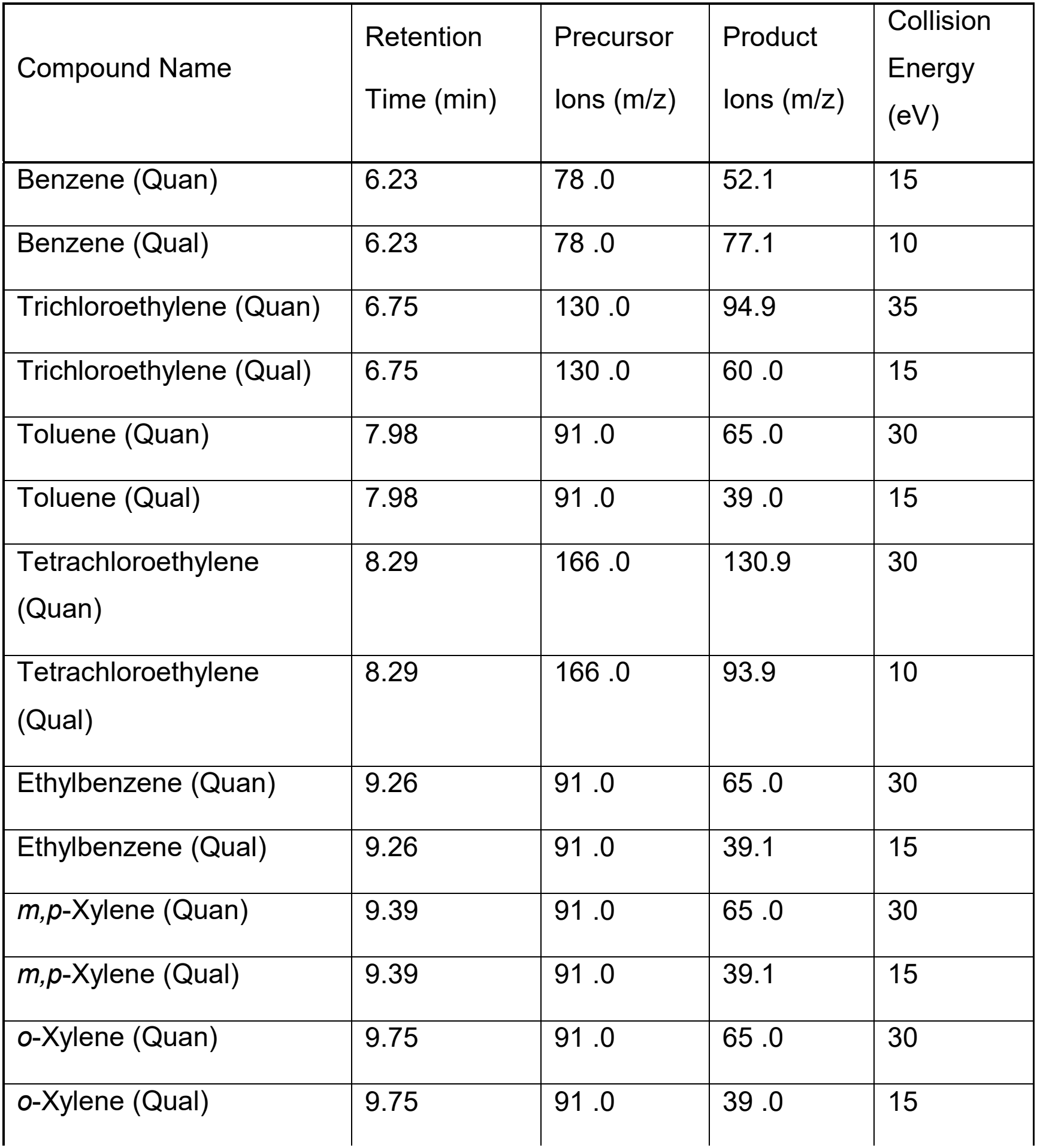

| Compound Name | Retention Time (min) | Precursor Ions (m/z) | Product Ions (m/z) | Collision Energy (eV) |
|---|---|---|---|---|
| Benzene (Quan) | 6.23 | 78 .0 | 52.1 | 15 |
| Benzene (Qual) | 6.23 | 78 .0 | 77.1 | 10 |
| Trichloroethylene (Quan) | 6.75 | 130 .0 | 94.9 | 35 |
| Trichloroethylene (Qual) | 6.75 | 130 .0 | 60 .0 | 15 |
| Toluene (Quan) | 7.98 | 91 .0 | 65 .0 | 30 |
| Toluene (Qual) | 7.98 | 91 .0 | 39 .0 | 15 |
| Tetrachloroethylene (Quan) | 8.29 | 166 .0 | 130.9 | 30 |
| Tetrachloroethylene (Qual) | 8.29 | 166 .0 | 93.9 | 10 |
| Ethylbenzene (Quan) | 9.26 | 91 .0 | 65 .0 | 30 |
| Ethylbenzene (Qual) | 9.26 | 91 .0 | 39.1 | 15 |
| *m,p*-Xylene (Quan) | 9.39 | 91 .0 | 65 .0 | 30 |
| *m,p*-Xylene (Qual) | 9.39 | 91 .0 | 39.1 | 15 |
| *o*-Xylene (Quan) | 9.75 | 91 .0 | 65 .0 | 30 |
| *o*-Xylene (Qual) | 9.75 | 91 .0 | 39 .0 | 15 |

### Behavioral and metabolic assessment

To assess body composition, we used an EchoMRI Body Composition Analyzer (Echo Medical System, Houston, TX). To assess anxiety-like behavior, the open field test was conducted and analyzed as previously described^37^. On test day, animals were transported from the housing room to the testing room and left to acclimate to the procedure room and testing environment for at least 1 h. Animals were provided with *ad libitum* water and food in the procedure room until testing. Silence was maintained during testing, and the areas were sanitized between mice with 70% ethanol, which was allowed to dry before proceeding. The open-field arena was 80.8cm x 80.8cm. The center of the arena was defined as a 40.4 cm x 40.4 cm square, and the four 20.2 cm x 20.2 cm corners were treated as periphery; total distance traveled was quantified with Any-Maze Video Tracking System© v 6.34. Testing took place during the light phase, in randomized order across groups, and the investigator was blinded to exposure group.

### Tissue collection and cell isolation

Mice were euthanized and tissues collected at 12 months of age, after 6 months of exposure. A sub-cohort of separate animals was collected at 9 months of age, after 3 months of exposure. Mice were anesthetized using Avertin (Sigma-Aldrich #T48402-25G, 250 mg/kg), perfused using 10 mL of ice-cold 1x PBS, and tissues were dissected. Tissue collection was done in the morning, and the order of collection alternated between exposure groups. Brain microglia were isolated using CD11b Microbeads (Miltenyi Biotec #130-093-634) following mechanical dissociation and enzymatic digestion, as described before^38^.

To isolate peripheral blood mononuclear cells (PBMCs), 1 mL of blood was collected into EDTA tubes via heart puncture before perfusion, layered on top of 1 mL of Histopaque-1077 (Sigma-Aldrich #10771), and spun down at 400 x g for 30 min at room temperature. The top layer of plasma was collected and frozen at -80°C to be used for a plasma proinflammatory panel. The opaque interface layer containing the PBMCs was transferred to a clean tube and washed by adding 1 mL of 1x PBS and centrifuging at 250 x g for 10 minutes at room temperature. The supernatant was removed, and the cells were incubated with CD11b UltraPure Microbeads (Miltenyi Biotec #130-126-725), following the same protocol as the microglia, and RNA was extracted from the PBMC pellet.

To isolate bone marrow-derived myeloid cells, cleaned femurs and tibiae were collected from the mice and placed in a 12-well plate with 3 mL of dMEM (Gibco #21041-025) with 10% FBS and 1% Antibiotic-Antimycotic (Gibco #15240-062). The bone marrow was then flushed from the femurs and tibiae shafts using dMEM. Cells were suspended, washed and centrifuged at 1800 rpm for 10 min at 4°C. The cell pellet was resuspended in 4 mL dMEM, passed through a tube with a mesh cap (Fisher Scientific #08-771-23), and divided into 4 tissue flasks with filter caps (Thermo Fisher #178905) with 10 mL of media. The cells were then maintained in a 5% CO2 incubator (Galaxy 170R, Eppendorf) at 37°C overnight. The next day, the media with the non-attached cells were collected and centrifuged at 1800 rpm for 10 min at 4°C. The cells then underwent dead cell removal (Miltenyi Biotec, #130-090-101), and CD11b+ cells were isolated using the CD11b Microbeads (Miltenyi Biotec #130-093-634), following the same protocol as microglia.

### Micro-Computed tomography (micro-CT)

Micro-CT was performed according to published guidelines^39^. The lumbar vertebrae (L5) were scanned using a high-resolution SkyScan micro-CT system (SkyScan 1172, Kontich, Belgium). Images were acquired using a 10 MP digital detector, 10W energy (60kV and 167 µA), and a 0.5 mm aluminum filter with a 9.7 μm image voxel size. We used a fixed global threshold method based on the manufacturer’s recommendations and preliminary studies, which showed that mineral variation between groups was not high enough to warrant adaptive thresholds. The trabecular measurements were taken at the vertebral body. Scanning and analysis were done by an investigator blinded to the exposure group, and bone parameters are named according to ASBMR recommendations.

### Plasma proinflammatory panel

To determine the concentrations of inflammatory cytokines in the blood of 12-month-old animals, plasma collected from the Histopaque top layer was run on a V-PLEX Mouse Proinflammatory Panel (MSD #K15048D). 50 uL of plasma (run in duplicate) was diluted 2-fold on the MSD plate. The plate was run following the manufacturer’s protocol, and the final calculated cytokine concentrations were adjusted for the dilution factor. Duplicate values were averaged. Samples from both groups were distributed across plates, and values were set to the lower limit of detection.

### RNA sequencing

RNA was extracted using the RNeasy Plus Micro Kit (Qiagen #74034). RNA-seq libraries were prepared using the Illumina Stranded Total RNA Prep with Ribo-Zero Plus (1-10 ng), including Unique Dual Index (UDI) Plate A, according to the manufacturer’s instructions. Libraries were sequenced on an Illumina NovaSeq platform using paired-end 51-bp reads (2 × 51 bp). Adapter trimming and low-quality sequences will were removed before alignment to the mouse (mm10) genome using STAR v2.7.5a default parameters to generate read counts per gene^40^. Reads were tabulated to gene regions using HTSeq-0.6.1p1^41^.

Each immune cell type was analyzed separately using iDEP v2.4.4^42^ as done previously^36,43^, with genes identified as Ensembl IDs where possible or gene symbols otherwise. Transcripts with a total raw read count <0.5 counts per million (CPM) in at least one sample were filtered out, and the remaining counts were normalized using rlog. Following a PCA analysis of the normalized counts, clear outliers were removed, with the final PCA plots shown in Fig. S2. Differentially expressed genes (DEGs) were determined using DESeq2 in iDEP with an FDR cutoff of 0.1 and a minimum fold change of 1.5 (Supplementary Table 1). DEGs were further processed for pathway analysis using iDEP enrichment analysis for KEGG pathways, Reactome, WikiPathways, and Gene Ontology (GO) terms (biological processes, molecular function, and cellular component) with an FDR cutoff of 0.1 (Supplementary Table 2). Plots were created with SR Plot (bioinformatics.com.cn/srplot). The Cytoscape (v.3.10.4) EnrichmentMap plugin^44^ was used to plot selected GO Biological Process, KEGG, and Reactome pathways shared between the 9-month-old bone marrow (BM) and microglia, with edges based on gene set overlap in the pathway DEGs and line width based on the number of shared DEGs (Supplementary Table 3). Using edge and node input, Cytoscape was also used to plot selected IDEP-enriched pathways (clustered into functional themes) from the 12-month-old tissues and the associated DEGs (Supplementary Table 4). The larger the gene node, the more tissues it is significant in, and the color indicates DEG upregulation (red) or downregulation (blue) in response to BTEX exposure. A Cytoscape STRING map was created for the shared Chaperone-mediated Protein Folding pathway using pathway DEGs from all three tissues.

To help detect any subtle, coordinated pathway shifts that otherwise might be missed by the DEG thresholds, Gene Set Enrichment Analysis (GSEA) was performed using the GSEA software (v. 4.3.3) (Supplementary Table 5). The rlog-normalized counts after initial 0.5 CPM filtering to remove low-expression genes were used with 10,000 gene set permutations and Signal2Noise ranking. The Mouse_Gene_Symbol_Remapping_MSigDB.v2026.1.Mm.chip was used to collapse and remap outdated gene symbols, and MSigDB v2026.1 Hallmark, WikiPathways, Reactome, and GO Biological Process and Molecular Functions gene sets were tested, with a minimum pathway size of 15 genes and a maximum of 500. Pathways were considered significant at FDR<0.05, and RStudio was used to plot selected pathways. Microglial activation states were scored against published signatures^45^, and because the gene names in the microglial gene sets and our data were in agreement, no renaming via the chip platform was done.

For further analysis of the 111 shared DEGs in bone marrow and microglia at 9 months old, we used the Cytoscape (v.3.10.4) ClueGO+CluePedia plugin to run a pathway analysis on the shared DEGs, using all genes that passed the initial 0.5 CPM filter in both tissues as the background (Supplementary Table 6). The resulting pathways were then clustered into functional themes and collapsed into four nodes for readability, with the associated DEGs attached to the nodes. The gene nodes are colored by directionality in the tissues, with red indicating upregulation in both BM and microglia, blue indicating downregulation in both, and purple indicating opposite directionality in the two tissues^46,47^.

To investigate the interaction of BTEX and aging, we combined RNA-seq from 9- and 12-month-old mice and analyzed it via IDEP as described above. To identify DEGs relating to the interaction of exposure and age, a DESeq2 interaction model was built (∼ Exposure +Age + Exposure:Age) with the air control samples and the 9-month-old samples acting as the reference levels and FDR and FC kept at 0.1 and 1.5 and IDEP pathway enrichment was conducted. To further analyze the pathways, we analyzed the DEGs from the interaction using Cytoscape ClueGO+CluePedia, with the reference background set to all genes that passed the 0.5 CPM filter (Supplementary Table 7).

### Cross-species transcriptomic comparisons

Hurricane Maria macaque blood transcriptome data were from Watowich et al. (2022)^33^ and genes were considered differentially expressed at FDR < 0.1. Mouse-macaque orthologs were identified using Ensembl BioMart and included if Ensembl listed the ortholog as high confidence. When there was more than one high-confidence ortholog (one-to-many or many-to-many), all high-confidence mappings were retained and not collapsed (11,624 of 19,512 tested mouse genes retained at least one high-confidence ortholog; of the 2,636 mouse genes that were differentially expressed in at least one tissue, 928 had no high-confidence ortholog and were excluded from the overlap analysis). Gene names are displayed as mouse and macaque gene symbols separated by a slash (e.g., Ms4a7/MS4A7), with a dash substituted for either symbol when unavailable. Overlap significance was assessed by a hypergeometric test using the list of high-confidence ortholog genes that were detected in both the mouse and macaque datasets in each individual tissue as background. P-values were adjusted across the tissue and age comparisons. Mouse-macaque orthologs shared across multiple of our mouse datasets were identified and plotted using RStudio.

### Aging and mortality transcriptome clocks

Aging and mortality signatures were assessed using the tAGE software (v.1.4.0) from Tyshkovskiy et al.^32^ (https://github.com/Gladyshev-Lab/tAge). The raw counts from the 12-month-old transcriptome datasets were processed via the tAGE pipeline using both Scaled and YuGene normalization, with a count threshold of 10 in at least 50% of samples. We applied the mouse multi-tissue Bayesian ridge (BR) Chronological Age, Expected Mortality, and Normalized Age clocks to each tissue separately, and we also tested microglia with the rodent brain BR Chronological Age clock. Differences between BTEX-exposed and control samples were tested with mixed-effects models, and the P values reported are unadjusted for multiple testing.

Additionally, we applied rodent module-specific mortality clocks (Elastic Net (EN) and Scaled normalization were the only clocks available at the time of analysis) separately to each tissue, standardized within each tissue, and compared BTEX and controls using ANOVA with Benjamini-Hochberg-corrected p-values.

### Statistical analysis

Datasets were analyzed using GraphPad Prism version 11.1.0 and the results were expressed as mean ± SEM. Group comparisons used two-tailed unpaired Student’s t-tests or Welch’s t-tests. To analyze body weight, we used a mixed-effects ANOVA followed by a Šídák post-hoc analysis. For all other comparisons, p < 0.05 was considered statistically significant, and exact p values are reported.

### Data availability

RNA-seq data deposition is in process. The data underlying each figure are provided as supplementary tables, which are available upon request.

## Results

### The experimental mixture reproduces the composition of residential air

To anchor the real-time exposure, we assembled three reference datasets (Fig. 1). Household-average concentrations were drawn from published summary statistics for 126 Detroit homes of children with asthma, measured by seven-day passive sampling with thermal-desorption GC–MS in 2009–2010^6^. Modeled outdoor concentrations were derived from the 2021 US EPA Multipollutant Platform, linked to 2020 Census block populations and aggregated to population-weighted census-tract means across five metropolitan areas. Household benzene varied by more than an order of magnitude, and the highest seven-day household average reached 71.6 µg m⁻³ (Fig. 1a). Our chamber concentrations of 0.012, 0.049, 0.006 and 0.029 ppm benzene, toluene, ethylbenzene and *m*-xylene correspond to 38.3, 184.7, 26.1 and 126.0 µg m⁻³ at 25 °C and 1 atm. On a molar basis the experimental mixture closely matched residential composition: benzene 12.5% versus 11.6%, toluene 51.0% versus 50.4%, ethylbenzene 6.3% versus 6.5% and xylenes 30.2% versus 31.5% (Fig. 1b). By contrast, modeled outdoor concentrations remained below 0.25 µg m⁻³ in most census tracts and passed that mark only in the New York and Los Angeles areas (Fig. 1c).

### Chronic BTEX exposure causes systemic inflammation, behavioral change, and trabecular bone loss

We exposed adult (6-month-old) UM-HET3 male mice to filtered air or BTEX (0.1 ppm total) from 6 to 12 months of age, on a schedule of six weeks on and two weeks off (Fig. 2). Chemical analysis confirmed that BTEX concentrations in food and drinking water from exposure chambers were higher than in control chambers and matched the goal composition (Fig. 2a,b), and brain benzene was 3-fold higher in exposed mice than in air-exposed mice (Fig. 2c; 13.84 ± 1.75 versus 4.875 ± 0.75 ng/g in exposed and filtered air mice, respectively; p=0.0042).

**Figure 2:**
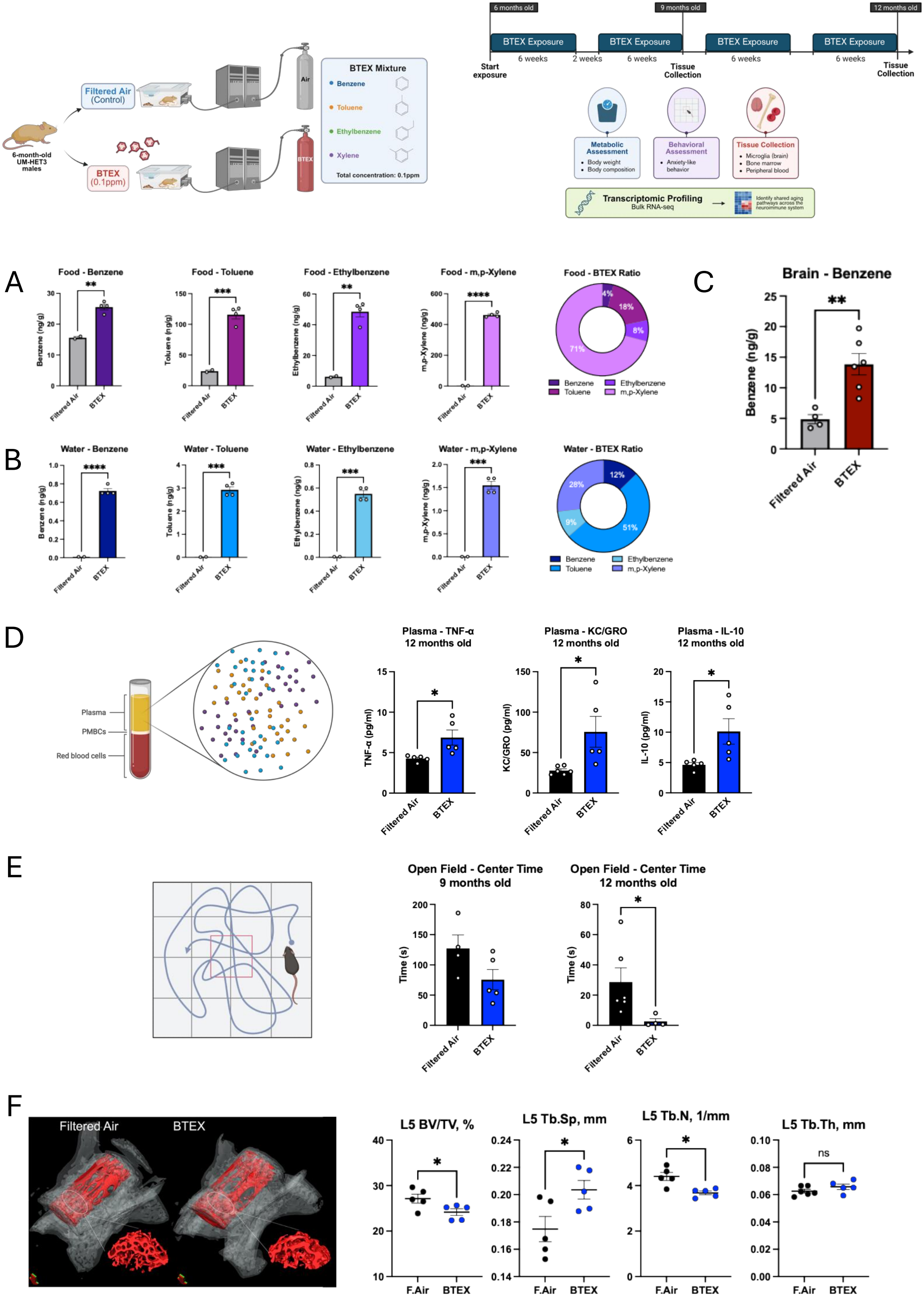
Chronic BTEX exposure causes systemic inflammation, vertebral trabecular loss and anxiety-like behavior. Schematic of the inhalation exposure system and experimental timeline. **a**,**b**, BTEX component concentrations and ratios in food and water following acute exposure; n = 2-4 samples per group, Student’s t-test. **c**, Brain benzene concentration in acutely exposed and control males; n = 4-6 per group, Student’s t-test. **d**, Plasma TNF-α, KC/GRO, IL-10; n = 5-6 per group, Student’s t-test. **e**, Open-field test at 9 and 12 months of age; n = 4-6 per group, Welch’s t-test. **f**, Micro-CT analysis of lumbar vertebral trabecular architecture at 12 months; n = 5-6 per group, Student’s t-test. Data are mean ± s.e.m. *P < 0.05, **P < 0.01, ***P < 0.001, ****P < 0.0001.

Body weight and composition (fat, lean and total mass) did not differ between exposed and control animals at any time point (Supplementary Fig. 1). After 6 months of exposure, plasma TNF-α, KC/GRO (CXCL1), and IL-10 were elevated in BTEX-exposed mice (p=0.03, p=0.02, p=0.03; Fig. 2d), which points to a sustained pro-inflammatory state. In the open-field test, exposed mice spent less time in the center zone than controls (p=0.04; Fig. 2e), suggesting anxiety-like behavior. Total distance traveled did not differ between groups (Supplementary Fig. 1c), indicating that the reduced center time reflects anxiety-like behavior rather than lower locomotion.

In the lumbar vertebra of the bone, a site where hematopoiesis is active, trabecular bone volume/total volume (BV/TV; filtered air versus BTEX, mean ± s.e.m.: 27.1 ± 1.9 versus 24.1 ± 1.4%, p=0.045), and trabecular number (4.4 ± 0.35 versus 3.6 ± 0.16 mm⁻¹, p=0.01) were lower in BTEX exposed mice, while trabecular separation was higher (0.17 ± 0.02 versus 0.2 ± 0.01 mm, p=0.03; Fig. 2f). This pattern may suggest increased bone remodeling and supports population data linking urinary VOC metabolites to decreased bone mineral density and increased osteoporosis^48^.

### BTEX induces tissue-specific transcriptional remodeling

To determine how BTEX alters the immune transcriptome and how it changes with continued exposure, we performed bulk RNA sequencing of microglia and bone marrow CD11b⁺ cells after 3 months of exposure (9 months of age; Fig. 3). After 6 months of exposure (12 months of age; Fig. 4), we profiled both tissues again and added a third compartment, peripheral blood mononuclear cells (PBMCs).

**Figure 3:**
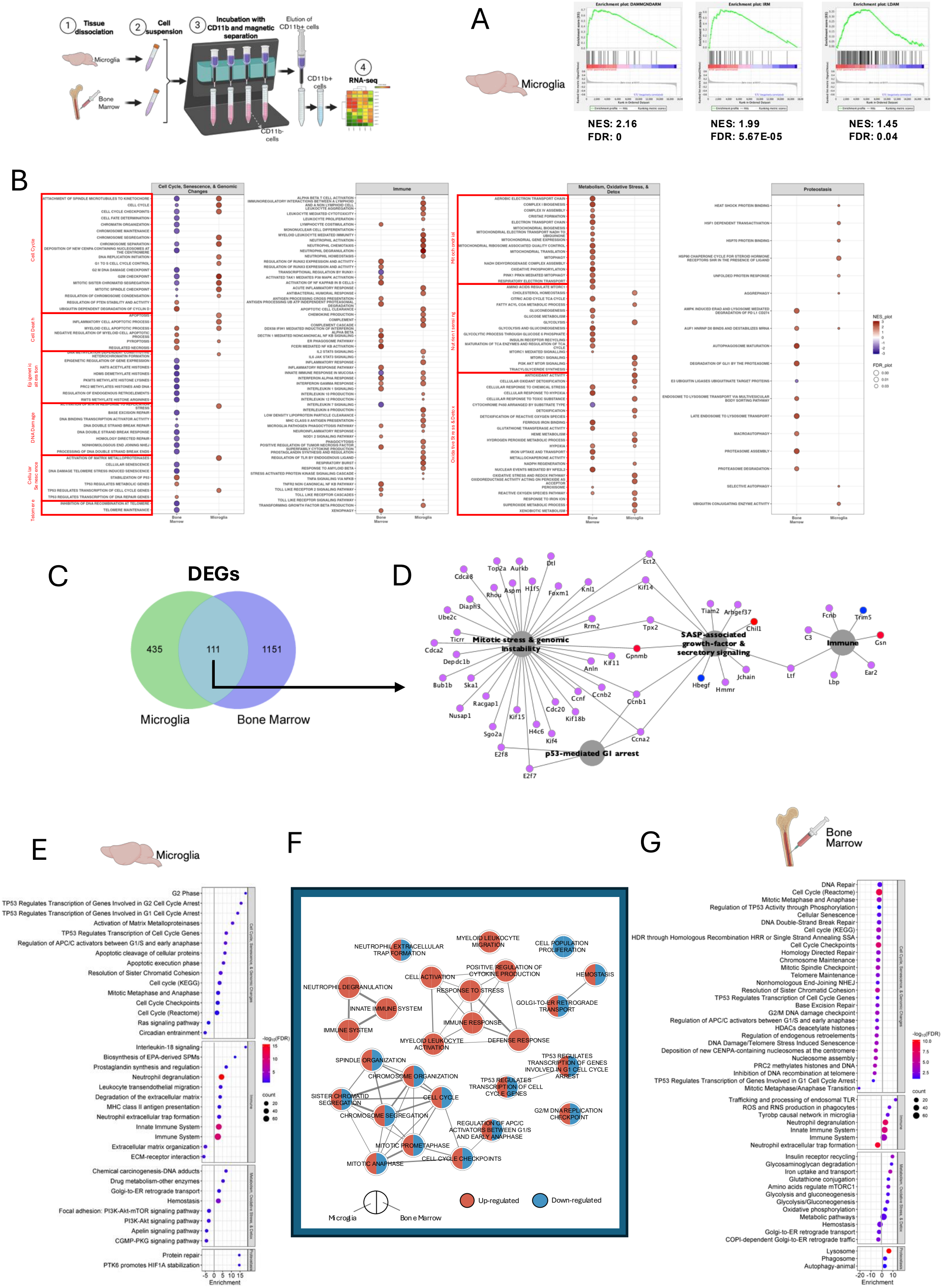
Transcriptomic profiling of microglia and bone marrow CD11b cells after 3 months of exposure (9 months of age). **a**, GSEA of microglial activation states (FDR < 0.05). **b**, GSEA overlay (FDR < 0.05) for bone marrow and microglia across cell cycle/senescence/genomic change, immune, metabolism/oxidative stress/detoxification, and proteostasis pathways. **c**, DESeq2 DEGs (FDR < 0.1, |FC| > 1.5) for microglia and bone marrow, with a Venn diagram of shared and unique DEGs. **d**, Cytoscape ClueGO/CluePedia pathway analysis of the 111 shared DEGs, clustered and collapsed into thematic nodes. **e**–**g**, DEG pathway enrichment (GO, KEGG, Reactome, WikiPathways) (FDR < 0.1) and the shared-pathway network for microglia and bone marrow, with pathway direction by tissue. n = 3–5 mice per group.

**Figure 4:**
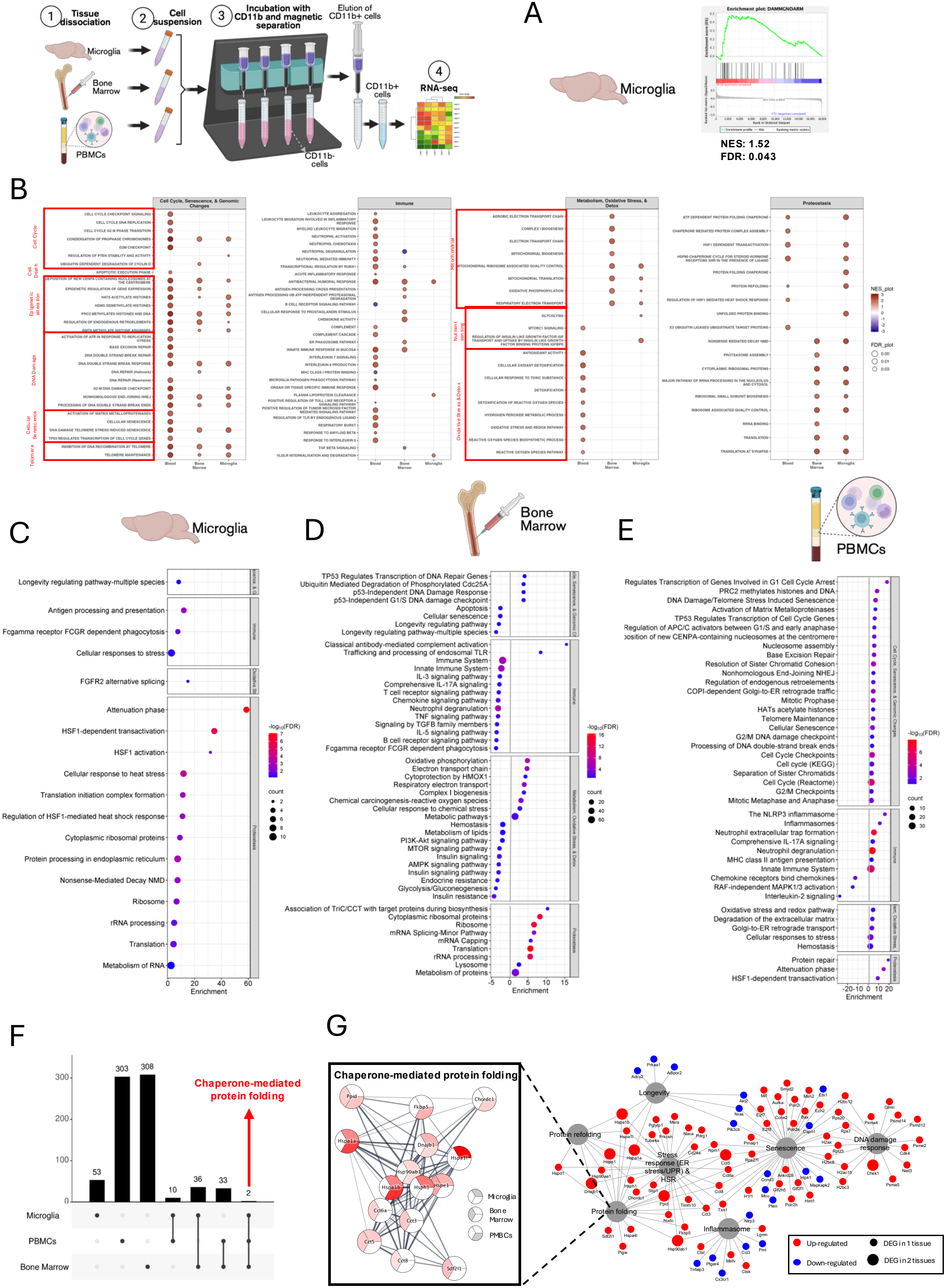
Multi-tissue transcriptomic landscape after 6 months of exposure (12 months of age). **a**, GSEA of microglial activation states (FDR < 0.05). **b**, GSEA overlay (FDR < 0.05) for PBMC, bone marrow, and microglia across the functional blocks in Fig. 3b. **c**–**e**, DEG pathway enrichment (GO, KEGG, Reactome, WikiPathways) by tissue (FDR < 0.1). **f**, UpSet plot of DEG-based enriched pathway overlap across microglia, PBMC, and bone marrow, highlighting chaperone-mediated protein folding as one of the only pathways shared by all three tissues. **g**, STRING network of chaperone-mediated protein folding DEGs and hub map of proteostasis-, senescence-, and inflammasome-related pathways and DEGs, colored by direction of change (red, up; blue, down). n = 4–5 animals per group.

#### 3 months of exposure produces compartment-specific remodeling

Gene set enrichment analysis (GSEA) of exposed microglia against gene sets for microglial activation states^49^ found three signatures enriched at 9 months: damage-activated microglia (DAM) (normalized enrichment score (NES) 2.16, FDR <0.001), interferon-responding microglia (NES 1.99, FDR 5.67 × 10⁻) and lipid-droplet-associated microglia (NES 1.45, FDR 0.04) (Fig. 3a).

Comparing microglia and bone marrow revealed convergence on cell cycle, senescence, genomic change, immune function, metabolism, oxidative stress, and proteostasis (Fig. 3b). After 3 months, BTEX changed the expression of 546 genes in microglia and 1,262 in bone marrow, and only 111 were common to both (20% of the microglial set and 9% of the bone marrow set) (Fig. 3c). The 111 shared genes were enriched for cell-cycle and senescence-associated pathways and ClueGO analysis resolved mitotic stress and genomic instability, p53-mediated G1 arrest, SASP-associated growth factor and secretory signaling, and immune signaling clusters (Fig. 3d). Pathway enrichment based on DEGs recovered categories like those from GSEA in microglia (Fig. 3e) and bone marrow (Fig. 3g). Directly comparing the microglia and bone marrow showed that immune networks moved in the same direction, whereas cell-cycle and senescence pathways went up in microglia and down in bone marrow (Fig. 3f), indicating that the two tissues responded differently to BTEX early in exposure.

#### 6 months of exposure drives convergence on senescence and chaperone-mediated proteostasis

At 6 months, GSEA of microglia against the activation-state signatures^49–51^ pointed mainly to the damage-activated state, so the earlier mix of interferon-responding and lipid-associated profiles had narrowed to a damage response (Fig. 4a). Hallmark and pathway-level GSEA across the tissues recovered functional blocks like those at 3 months (Fig. 4b), and DEG-based enrichment in microglia (Fig. 4c), bone marrow (Fig. 4d) and PBMC (Fig. 4e) supported the GSEA results. Microglial DEGs were dominated by HSF1-dependent transactivation, the heat stress response, and ribosomal and endoplasmic reticulum protein processing. Cell-cycle and genomic-change programs were significantly up (FDR < 0.1) in PBMC and bone marrow (Fig. 4c–e), whereas DEG-based enrichment in microglia showed mainly upregulation of the longevity-regulating pathway. A senescence-associated transcriptional program that was absent or suppressed after 3 months of exposure was induced in all 3 compartments after 6 months. Continued exposure therefore produced an escalating and increasingly synchronized senescence phenotype across the neuroimmune axis. We identified 53 DEG-based enriched pathways in microglia, 303 in PBMC and 308 in bone marrow, with 10 pathways shared by microglia and PBMC, 36 by microglia and bone marrow, and 33 by PBMC and bone marrow (Fig. 4f). The shared pathways in all 3 compartments converged on chaperone-mediated protein folding, indicating that chaperone-mediated proteostasis is a candidate conserved response to sustained BTEX exposure. A Cytoscape map of the 6-month DEG-based enriched pathways highlights clusters for longevity, stress response, protein folding, inflammasome, senescence, and DNA damage (Fig. 4g).

### Exposure and age interact to reorganize proteostasis and senescence programs

To follow how the response changes with continued exposure, we compared the 3- and 6-month transcriptomes of microglia (Fig. 5a–c) and bone marrow (Fig. 5d–f) and tested for an interaction between exposure and age. In microglia, the HSF1-driven heat-shock and chaperone response was present at 3 months of exposure (9 months of age) and persisted at 6 months (12 months of age). Bone marrow followed a different course. At 3 months it showed an autophagic–lysosomal and proteasomal degradation response, which by 6 months had shifted toward ribosome biogenesis, translational quality control and proteasome assembly, a program that microglia largely shared by then. Senescence gene sets, including those for DNA damage/telomere stress-induced senescence, were downregulated in bone marrow and not significantly enriched in microglia at 3 months. By 6 months, however, it was robustly upregulated in both tissues, together with DNA damage response and telomere maintenance genes, while pro-survival and pro-proliferative signaling was selectively reduced; thus, the two tissues converge on a shared senescence program with continued exposure.

**Figure 5:**
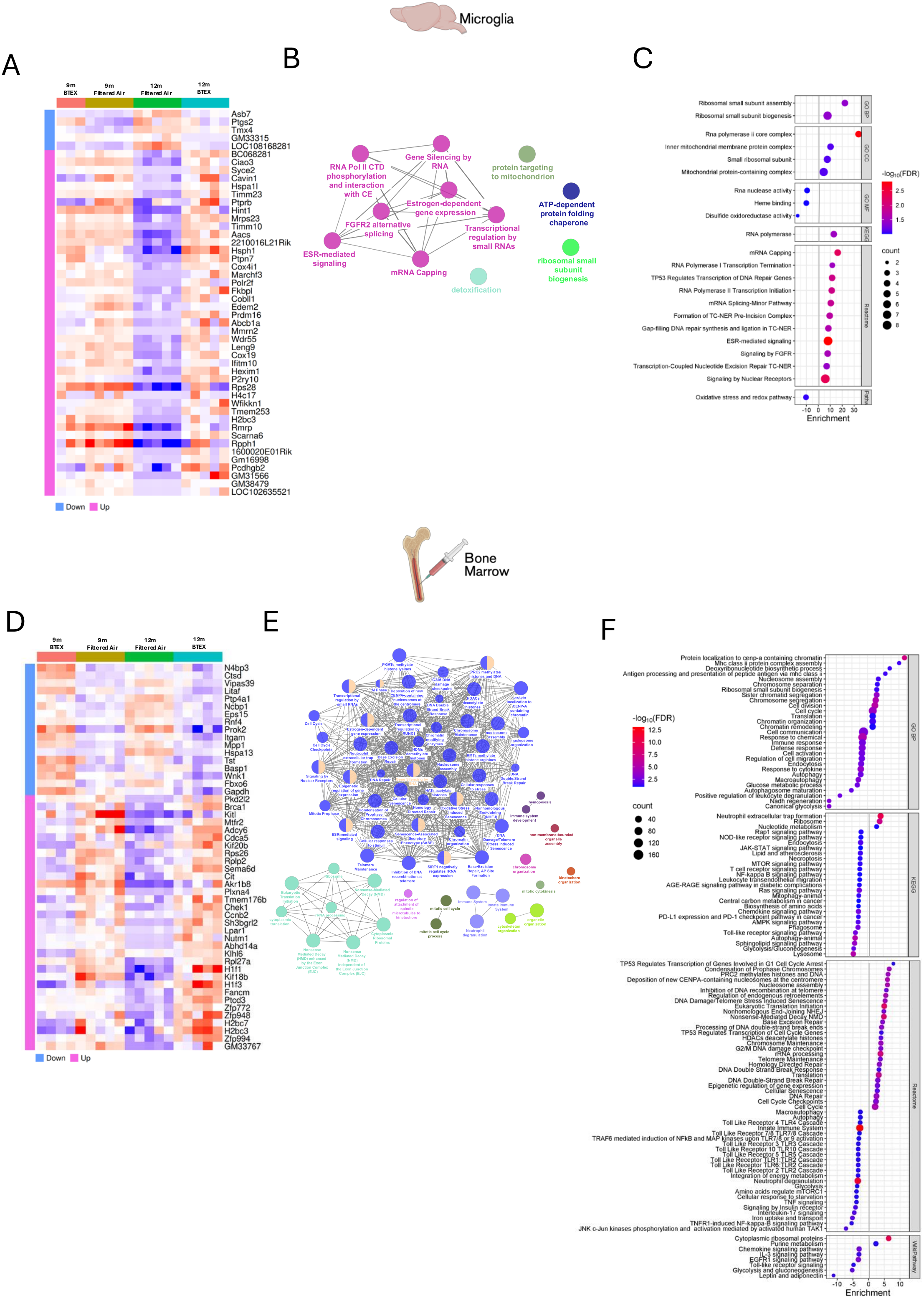
Interaction of BTEX exposure and age. **a**,**d**, Heatmaps of the top 50 DEGs from the exposure × age interaction term for microglia (**a**) and bone marrow (**d**). **b**,**e**, Cytoscape ClueGO/CluePedia pathway analysis of the interaction DEGs. **c**,**f**, iDEP pathway enrichment showing the directional shift in DEG-based pathways. DEGs, FDR < 0.1, |FC| > 1.5; pathways, FDR < 0.1. n = 3–5 animals per group.

To ask whether the BTEX response engages programs shared with other environmental stressors in primates, we compared our DEG sets with blood transcriptomes from free-ranging rhesus macaques sampled before and after Hurricane Maria^33^. In that population, the hurricane shifted immune gene expression toward an older profile, equivalent to about 2 years of chronological aging. Although exposure to VOCs was not measured in these animals, the dataset provides a rare *in vivo* reference for environmentally driven immune aging in a long-lived primate, and we therefore compared the two responses (Fig. 6a,b). Overlap was significant at 3 months of exposure in the bone marrow (p=0.038, fold enrichment 1.64) and in microglia (p=5.799 × 10⁻^9^, fold enrichment 7.57) and PBMC (p=2.873 × 10⁻^4^, fold enrichment 3.04) following 6 months of exposure (12 months old). The overlap trended toward microglia (p=0.0627, fold enrichment 1.87) at 3 months and bone marrow (p=0.0691, fold enrichment 1.51) at 6 months of exposure. However, the shared genes were mostly discordant. In PBMC, discordant genes were dominated by the HSP family: *Hspa1b, Dnajb1, Hsp90ab1 and Chordc1* were raised by BTEX and lowered in hurricane-exposed macaques. Microglia showed the strongest enrichment, with 11 of 13 shared DEGs discordant and mostly HSP genes. In bone marrow, the discordant genes were ribosomal proteins, up in BTEX-exposed mice and down in macaques. BTEX and a natural disaster therefore shared a set of stress-responsive genes, but heat-shock and chaperone genes moved in opposite directions.

**Figure 6:**
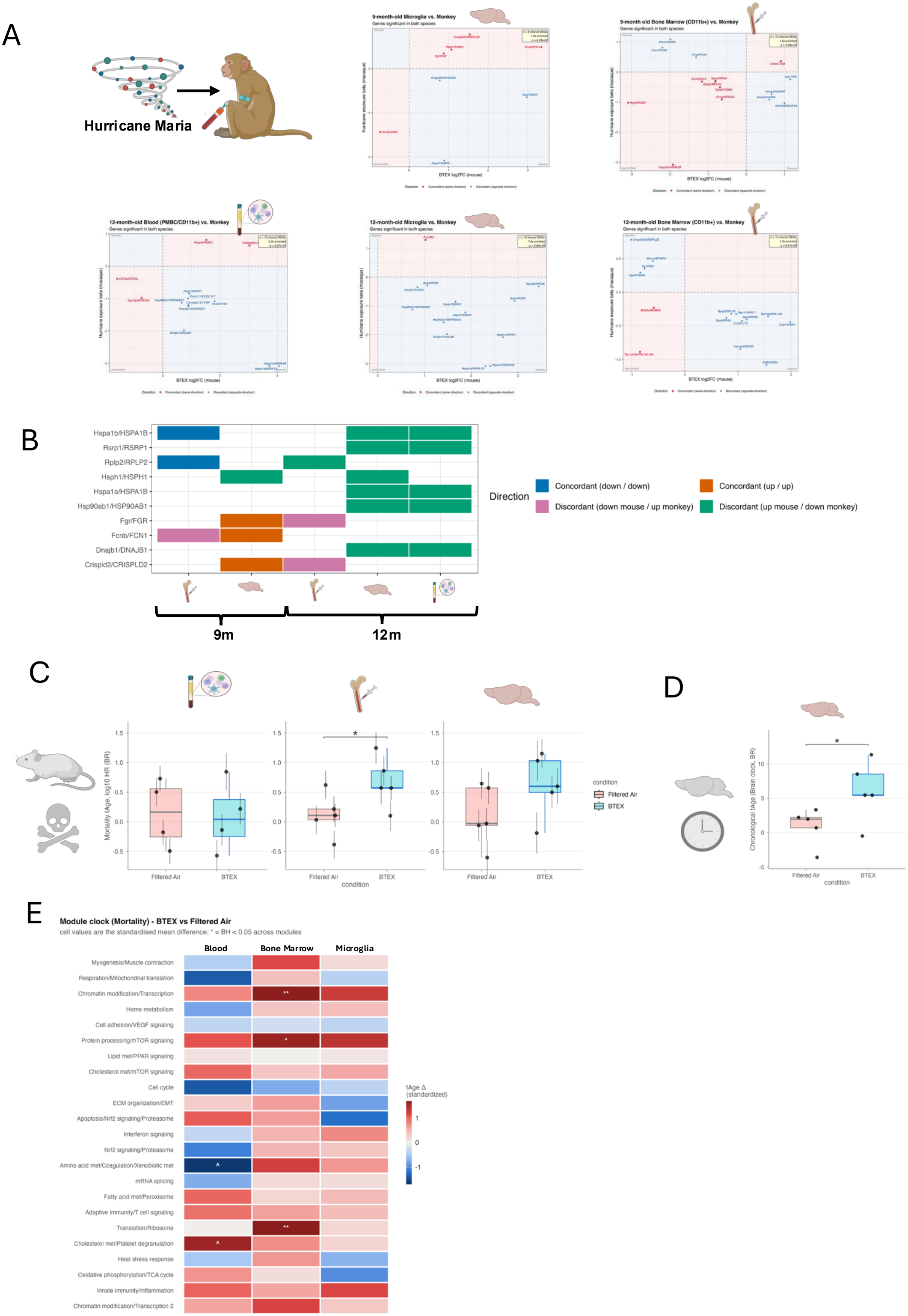
Conserved cross-species response to environmental stress and a shift toward a mortality-predicting transcriptional state. **a**, Quadrant plots of BTEX log₂FC (mouse) versus hurricane beta coefficient (macaque) for mouse PBMC, bone marrow, and microglia. Red circles, concordant; grey diamonds, discordant. Inset: n, fold enrichment, and hypergeometric P. **b**, Shared mouse–macaque DEGs across mouse ages and tissues. **c**, Mortality tAge of immune cells from 12-month-old exposed and control animals, using the Scaled-normalized multi-tissue mouse mortality clock, with raw unadjusted P values from mixed-effects models; tAge point estimates ± s.d. **d**, Chronological tAge of microglia from 12-month-old exposed and control males, estimated with the Scaled-normalized rodent brain clock; raw unadjusted P from mixed-effects models; tAge point estimates ± s.d. **e**, Standardized mortality tAge differences across rodent module-specific mortality clocks; Benjamini–Hochberg-adjusted ANOVA. ^P < 0.1, *P < 0.05, **P < 0.01. n = 3–5 mice per group.

### BTEX shifts immune transcriptomes toward a mortality-predicting state

To test whether BTEX moves immune cells toward a state that predicts mortality, we projected the 12-month transcriptomes onto cross-species mortality clocks built from more than 11,000 mouse, rat, macaque and human transcriptomes^32^ (Fig. 6c–e). BTEX significantly increased the predicted mortality of bone marrow cells [tAge estimate, 95% CI, p=0.02]. A brain-specific clock likewise assigned exposed microglia a significantly older chronological age than controls (p=0.03). 6 months of residential-level BTEX exposure therefore shifted bone marrow toward a transcriptional state that predicts higher mortality and microglia toward an older brain profile. Because UM-HET3 mice at 12 months are not yet aged, these shifts indicate a move toward an aging-associated profile relative to age-matched controls. The genes driving the bone marrow signal belong to chromatin modification and transcription, protein processing and mTOR signaling, and translation and ribosome programs, the same proteostasis and cell-cycle processes altered in our analyses. Bone marrow also carried a mortality signal, consistent with the sensitivity of myeloid progenitors to low-level benzene in exposed workers^52^ and with the trabecular loss (Fig. 2f).

## Discussion

We show that chronic BTEX exposure at concentrations found in residential settings shifts immune cells in the brain and periphery toward an aging-associated state. Exposed mice developed systemic inflammation, anxiety-like behavior, and trabecular bone loss without change in body weight. In microglia, bone marrow, and PBMCs, transcriptional responses were compartment-specific after 3 months and converged after 6 months on a shared senescence, DNA damage, and chaperone-mediated proteostasis program. Importantly, the bone marrow signature aligned with a cross-species transcriptional profile that predicts mortality. To our knowledge, no previous study has tested how a BTEX mixture at residential concentrations affects immune cells or followed that response across the brain, bone marrow, and blood in a genetically heterogeneous mouse model.

A global analysis of 757 locations showed that ambient BTEX is associated with higher mortality, but the underlying mechanisms remain unknown^15^. That study examined short-term exposure and relied on modeled outdoor levels, which can understate what people breathe indoors (Fig. 1). Our data show that chronic exposure at residential levels is biologically active in immune cells, providing a plausible route from BTEX exposure to the mortality risk seen in human observational studies.

Our findings support the proposal that the exposome is a main driver of systemic chronic inflammation^53^. In 210 healthy twins aged 8 to 82 years, non-heritable factors accounted for most of the differences in immune parameters^54^, and environmental toxicants, including air pollutants, are among the factors thought to induce the senescence-associated secretory phenotype^53^. BTEX reproduced both features under controlled conditions. It raised circulating TNF-α, KC/GRO, and IL-10 and induced senescence-associated programs in three immune compartments. In 140 pregnant women, higher estimated ambient BTEX at the home address was associated with higher serum TNF-α^55^, similar to our exposed mice, and at outdoor concentrations that may underestimate indoor exposure. The inflammatory aging clock iAge, built from the blood immunome of 1,001 individuals, showed that systemic inflammation tracks multimorbidity, immunosenescence, frailty, and cardiovascular aging^56^. Together, these findings link residential exposure to inflammatory pathways in mice and people and support the possibility that BTEX contributes to inflammaging. Our data suggest that individuals with higher BTEX exposure exhibit a higher inflammatory age.

BTEX exposure did not change body weight or composition, so the inflammatory, behavioral, and skeletal phenotypes are not secondary to altered growth or adiposity, as in our previous benzene work^35^. Elevated TNF-α can drive microglial activation, so this systemic signal may be one route by which inhaled BTEX reaches the brain, in addition to direct entry of VOCs into the CNS^57^. By 12 months, exposed mice spent significantly less time in the center of the open field, while total distance traveled was unchanged, indicating anxiety-like behavior and not reduced locomotion. This agrees with epidemiological data linking ambient benzene to dementia^10^ and psychiatric^58^ disorders in urban adults^10^, and with evidence that microglia are key immune cells in the neurological effects of air pollution^20,23,57^. Trabecular number was lower and separation higher in the lumbar vertebra, consistent with population data linking urinary VOC metabolites to lower bone mineral density^48^. TNF-α promotes osteoclast differentiation^59^, and because the hematopoietic niche lies partly near trabecular bone, remodeling there could influence the bone marrow cells^60^.

The same exposure produced different responses in different cells, and these responses converged with time. After 3 months, microglia showed a coordinated heat-shock response across major chaperone classes, whereas bone marrow engaged degradative proteostasis, and senescence and cell-cycle pathways moved in opposite directions. Heat-shock and stress-response genes are also features of an intermediate state through which hippocampal microglia pass with age^61^, so BTEX may push these cells along a trajectory that normally develops with age. After 6 months, ‘senescence’, ‘DNA damage’ and ‘chromatin’ programs, which were absent or suppressed at 3 months, were induced in microglia, bone marrow and blood, and ‘chaperone-mediated protein folding’ was shared by all three. Environmental stressors can precipitate senescence, as urban particulate matter does in bone marrow-derived macrophages^62^, and benzene does in hematopoietic cells at higher doses^16^. Convergence of tissue-specific responses on a common program suggests that immune cells respond to a shared systemic signal, possibly through the lung–brain axis, where air pollution-induced circulating factors prime microglia^63^, and senescent immune cells can themselves drive senescence in solid organs^64^. Exposure time and chronological age advance together in this design, so the exposure x age analysis supports, but cannot prove, that senescence accumulates with continued exposure. Together, our data place the immune system as a potential entry point through which environmental exposures contribute to systemic aging.

To test whether the BTEX response resembles the immune signature of another environmental stressor, we compared it with blood transcriptomes from free-ranging macaques before and after Hurricane Maria, which shifted immune gene expression toward an older profile^33^. The responses overlapped significantly in blood, bone marrow, and microglia, indicating a shared set of stress-responsive genes. However, heat-shock genes moved in opposite directions: BTEX raised *Hspa1b, Dnajb1, Hsp90ab1, and Chordc1,* whereas the hurricane lowered *HSF1-*regulated genes^33^. This may reflect differences in exposure and in cell type. Importantly, chaperone induction may be an early, adaptive response that gives way to attenuation when stress persists, as HSF1 binding and heat-shock inducibility decline with age in rodent tissue and in senescent human cells, and proteostasis collapses early in adult life in invertebrates^65–67^. Our mice may still be in the inducible phase, and whether longer exposure shifts the response to an attenuated state can be tested with longer exposure or an HSF1 loss-of-function manipulation.

Using the cross-species clocks of Tyshkovskiy *et al.*, built from more than 11,000 mouse, rat, macaque and human transcriptomes, BTEX significantly raised the predicted mortality of bone marrow cells^32^, and a brain-specific rodent clock assigned exposed microglia a significantly older chronological age^32^. Because 12-month-old UM-HET3 mice are adults, and not yet aged, these results indicate that BTEX moved immune cells toward an older state. The genes driving the bone marrow signal belong to chromatin modification, protein processing, mTOR signaling, and translation, the same processes that dominated our proteostasis and senescence analyses, and the signal is consistent with human data showing that myeloid progenitors are most sensitive to low-level benzene in exposed workers^52^. Because these clocks capture programs shared across species, including humans, our results support the relevance of the mouse response to human biology and suggest a plausible route for the mortality associations in the global analysis^15^. Because UM-HET3 mice are genetically heterogeneous, the response is not specific to a single inbred background. For communities with a chronic VOC burden, this identifies the immune system as a target for monitoring and, potentially, intervention.

Several limitations should be considered. First, we studied only male mice. In our previous work with benzene at 50 ppm, female mice were resistant to the metabolic and inflammatory effects of exposure^35,36^, which led us to focus on males. Whether females respond to a low-dose BTEX mixture remains to be tested. Second, we cannot fully separate the effect of continued exposure from that of aging. Third, bulk RNA-sequencing cannot distinguish changes in cell composition from changes in cell-intrinsic expression, so we focused on pathways that were consistent across tissues and time points. Moreover, we based the exposure on measurements from Detroit homes, and indoor concentrations depend on local sources, so levels in other settings may differ. Finally, the clocks predict mortality from gene expression, and we did not collect lifespan data, so the alignment with mortality remains a molecular prediction only.

In summary, chronic, low-dose residential BTEX exposure engaged senescence and proteostasis programs in immune cells *in vivo*, and because this exposure is prevalent, measurable and modifiable, our data identify it as a candidate environmental contributor to immune aging.

## Supplementary Figures

**Supplementary Figure 1:**
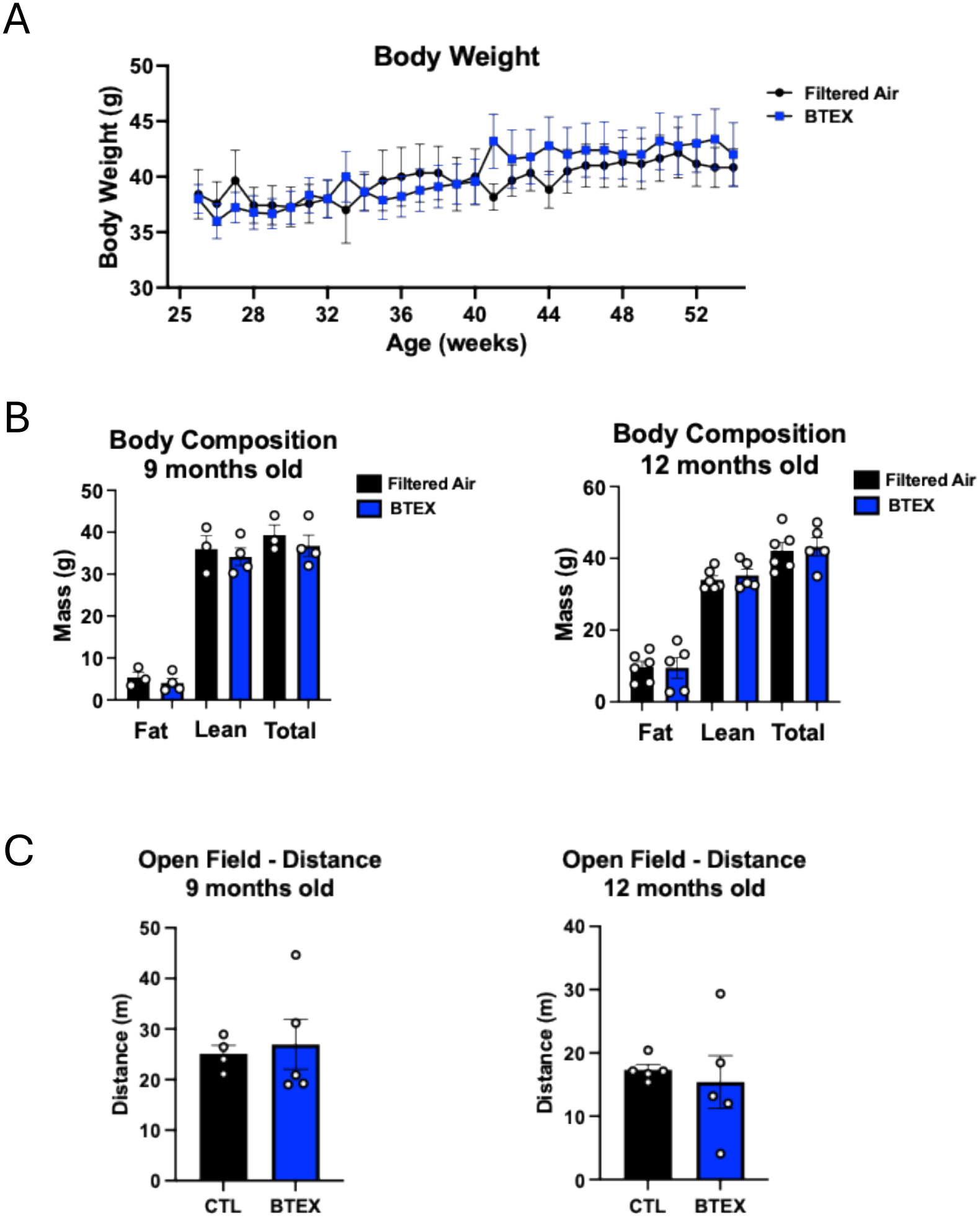
Body weight, composition, and open field distance. **a**, Body weight of exposed and control males, n = 4-9 per group. **b**, Body composition at 9 and 12 months of age, n = 3-6 per group. **c,** Total distance traveled in the open field test, n = 4-5 per group. Mean ± s.e.m.; body weight by mixed-effects ANOVA with Šidák post hoc tests, body composition by Student’s t-test, open field distance by Welch’s t-test.

**Supplementary Figure 2:**
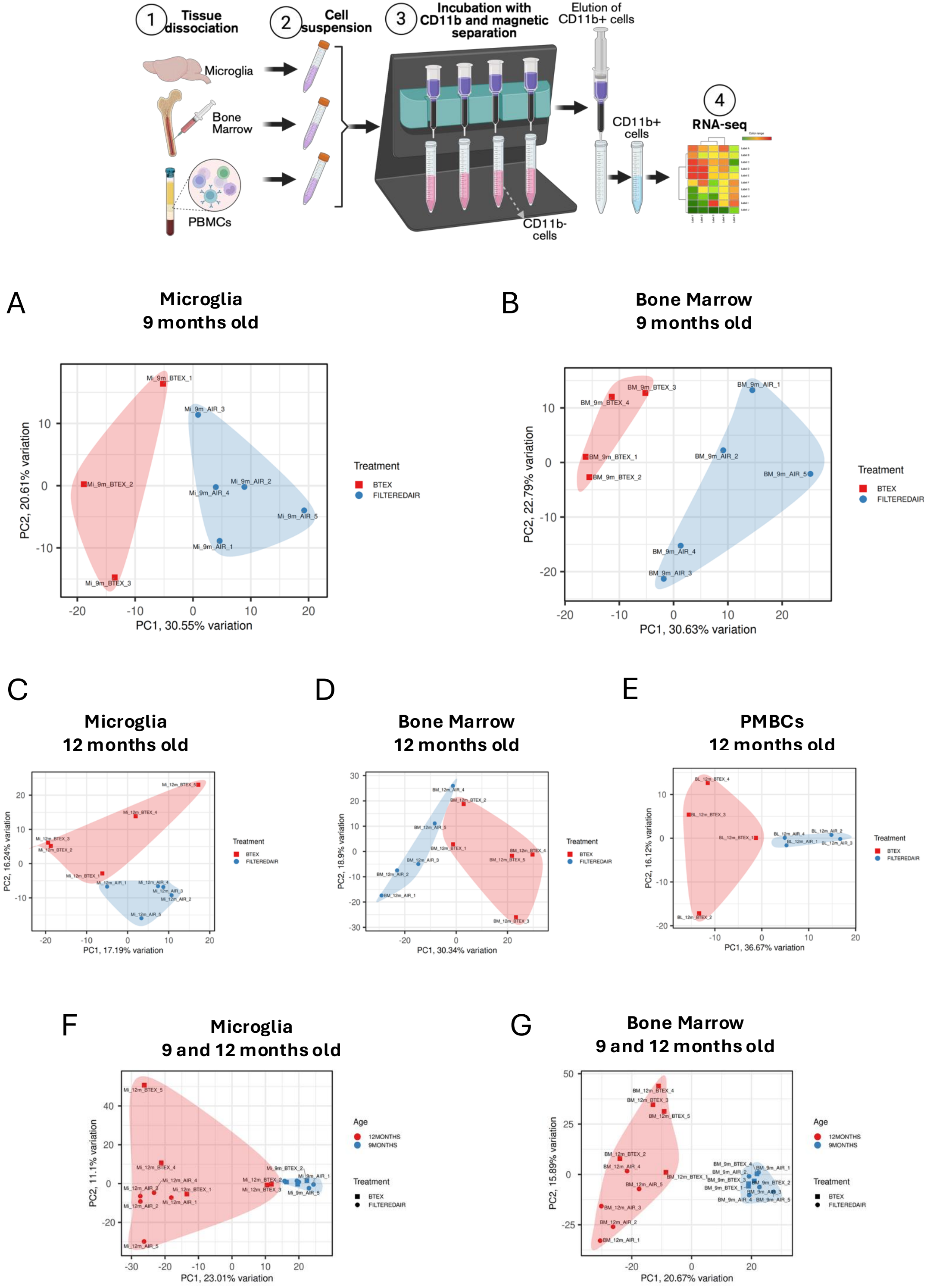
Principal component analysis of exposed immune cell transcriptomes. Schematic of magnetic bead isolation of CD11b⁺ cells from brain (microglia), bone marrow, and PBMC. **a**,**b**, 9-month-old animals. **c**–**e**, 12-month-old animals. **f**,**g**, Combined 9- and 12-month datasets. n = 3–5 mice per group.

**Supplementary Figure 3:**
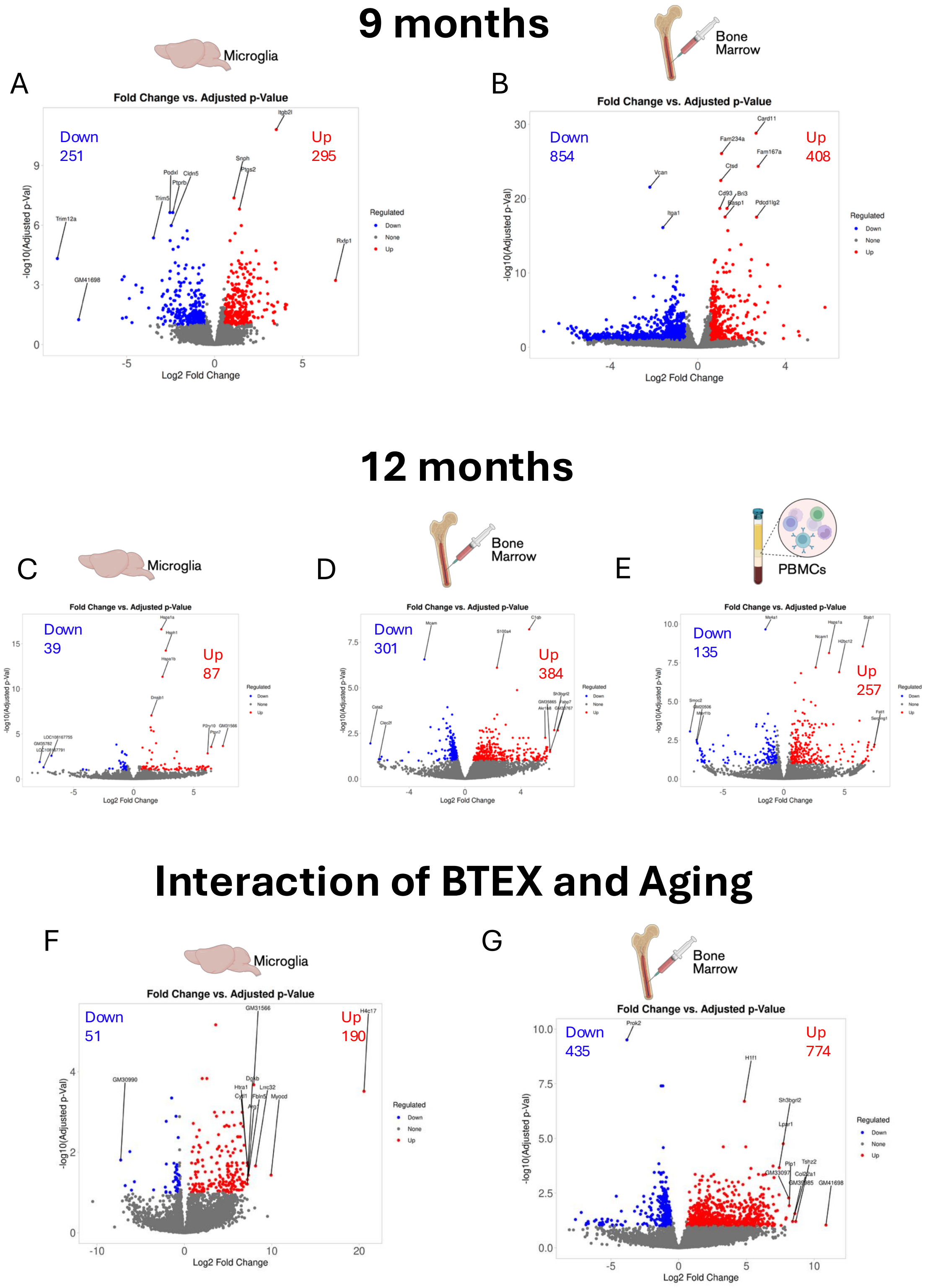
Differentially expressed genes. **a,b**, Volcano plots for 9-month-old animals. **c**–**e**, Volcano plots for 12-month-old animals. **f**,**g**, Volcano plots of exposure × age interaction DEGs. DEGs: FDR < 0.1, |FC| > 1.5. n = 3–5 mice per group.

## Supplementary Table Legends

**Supplementary Table 1 | Differentially expressed genes.** Differentially expressed genes (DEGs) in microglia, bone marrow CD11b⁺ cells, and PBMCs from 9-month-old and 12-month-old mice, determined via DESeq2 analysis (FDR < 0.1, |FC| > 1.5). Each tissue and age was analyzed individually.

**Supplementary Table 2 | DEG-based enriched pathways.** Significantly enriched pathways (FDR < 0.1) from differentially expressed genes (DEGs), determined using IDEP v.2.4.4. Each tissue and age was analyzed individually.

**Supplementary Table 3 | Cytoscape Enrichment Map of selected shared pathways between 9-month-old microglia and bone marrow CD11b cells.** A subset of shared pathways from IDEP DEG-based pathway enrichment analysis for 9-month-old microglia and bone marrow CD11b⁺ cells, plotted using Cytoscape EnrichmentMap. Nodes are shared pathways, colored by tissue pathway direction, and edges are based on gene set overlap.

**Supplementary Table 4 | Cytoscape hub map of selected enriched pathways in 12-month-old tissues.** Selected pathways from IDEP DEG-based pathway enrichment analysis for each tissue, clustered into functional themes. Node and edge inputs used to generate map using Cytoscape. DEGs contributing to the significantly enriched Chaperone-mediated Protein Folding pathway from each tissue, used to generate a STRING map using Cytoscape.

**Supplementary Table 5 | Gene Set Enrichment Analysis (GSEA).** GSEA enrichment analysis for microglia, bone marrow CD11b⁺ cells, and PBMCs from 9-month-old and 12-month-old mice, analyzed using GSEA software. Pathways were considered significant at FDR < 0.05. Each tissue and age was analyzed individually.

**Supplementary Table 6 | 9-month-old microglia and bone marrow shared DEG pathway analysis.** List of shared DEGs (FDR < 0.1, |FC| > 1.5) between the microglia and bone marrow CD11b⁺ cells at 9-months-old, along with the background gene set used for Cytoscape ClueGO+CluePedia analysis. Results of the ClueGO+CluePedia analysis and manual functional clustering for the figure.

**Supplementary Table 7 | BTEX and Aging Interaction Analysis.** Results from the BTEX and Aging Interaction analysis conducted via IDEP, including differentially expressed genes (FDR < 0.1, |FC| > 1.5) from the interaction factor, the enriched pathways (FDR < 0.1) from the DEGs, and the Cytoscape ClueGO+CluePedia results from the DEGs. Each tissue was analyzed individually.

## Disclosures and statements

### Author contributions

M.S. and S.Y. conceived and designed the study, secured funding, supervised the work and interpreted the data. S.S. performed the animal exposures, tissue collection, cell isolation and RNA sequencing analyses, prepared the figures and wrote the first draft of the manuscript. L.K., D.S., H.J., D.H.M., N.W.D. and L.S. contributed to animal exposures, behavioral testing, tissue collection and sample processing. K.G. performed genomics analysis. J.W. and B.G. performed the chemical analysis of BTEX in food, water, and brain tissue. S.J.K. performed the analysis of residential and modeled outdoor exposure data and statistical analysis. M.S., S.J.K., and S.Y. edited the manuscript, and all authors reviewed and approved the final version.

### Ethics

All animal procedures were reviewed and approved by the Institutional Animal Care and Use Committee of Wayne State University and conducted in accordance with the NIH Guide for the Care and Use of Laboratory Animals.

## Acknowledgments

“Schematics and Icons” created in BioRender. Sadagurski, M. (https://BioRender.com/5m8wgar) is licensed under CC BY 4.0.

